# Exercise Preserves Autophagosome-Associated Mitochondrial Protein Accumulation and Reduces Hepatic Steatosis Despite DRP1 deletion

**DOI:** 10.64898/2026.12.18.775231

**Authors:** Benjamin A. Kugler, Edziu Franczak, Sebastian F. Salathe, Marcus Crawford, Frederick B. Boakye, Julie Allen, Hiromi Sesaki, Wen-Xing Ding, Shawn C. Burgess, John Thyfault

**Author notes:** **Corresponding Author’s name, mailing address, telephone number, and e-mail address:** John P. Thyfault, PhD, Professor -Department of Cell Biology and Physiology and Internal Medicine University of Kansas Medical Center, Kansas City, KS 66160, Senior Scientist -Kansas City VA Medical Center.

## Abstract

Acute exercise promotes hepatic dynamin-related protein 1 (DRP1) recruitment and mitophagy associated signaling, but whether DRP1 is required for exercise induced mitochondrial quality control and improvement in hepatic steatosis remains unknown. To investigate this, high-fat-diet-fed male and female *Dnm1l*-floxed mice received AAV8-TBG-GFP (control) or AAV-TBG-Cre to induce liver specific DRP1 deletion (LDRP1KO). Mice underwent acute treadmill exercise with saline or leupeptin administration to assess mitophagy associated mitochondrial protein accumulation, or six weeks of voluntary wheel running (VWR) to evaluate hepatic steatosis and mitochondrial function. Hepatic DRP1 deletion increased mitochondrial ubiquitin and P62 abundance and altered mitophagy receptor profiles. Despite these changes, acute exercise increased leupeptin-induced autophagosome associated protein accumulation in females regardless of genotype, whereas no comparable response was observed in males. DRP1 deletion also remodeled the mitochondrial metabolic proteome, characterized by reduced Complex I and increased Complex II and TCA cycle protein abundance. In the acute exercise cohort, DRP1 deletion increased basal mitochondrial respiration and reduced coupling control ratio. Following prolonged deletion, mitochondrial respiratory alterations were sex and substrate dependent, with increased H_2_O_2_ emission in males. Hepatic DRP1 deletion increased triglyceride accumulation in both sexes, however, VWR reduced hepatic triglycerides despite alterations in mitochondrial function. These findings demonstrate that hepatic DRP1 deletion alters mitochondrial quality control signaling and respiratory function without preventing exercise induced autophagosome associated protein accumulation in females or the beneficial effect of chronic exercise on hepatic steatosis.

## 1. INTRODUCTION

Metabolic dysfunction-associated steatotic liver disease (MASLD), characterized by hepatic lipid accumulation, is accompanied by an initial, compensatory increase in mitochondrial oxidative capacity, including elevated fatty acid oxidation (FAO), mitochondrial respiration, and TCA cycle flux [1, 2].

However, as the disease progresses toward metabolic dysfunction-associated steatohepatitis (MASH), characterized by inflammation and fibrosis, mitochondrial respiratory capacity and FAO decline, while oxidative stress and reactive oxygen species (ROS) production increase [2, 3]. Regular exercise is a metabolic stimulus that significantly reduces the risk of multiple metabolic diseases [4]. In the liver, exercise lowers intrahepatic lipid content and inflammation, protecting against and reversing MASLD. We and others have shown that the hepatoprotective effects of exercise are strongly associated with enhanced hepatic mitochondrial function, including increased FAO, improved coupling efficiency, and reduced H O emission [5–10]. Despite these well-established adaptations, the molecular mechanisms coordinating hepatic mitochondrial function in response to exercise remain incompletely defined.

Dynamin-related protein 1 (DRP1) is a key regulator of mitochondrial fission and morphology, and its reduced abundance and activity in human hepatic steatosis are associated with rounded, swollen, and hypodense mitochondria [2]. This decline in DRP1 is further exacerbated during the transition to steatohepatitis and is accompanied by reduced FAO and mitochondrial respiratory capacity [2]. Similarly, rodent models of steatohepatitis exhibit reduced DRP1 protein abundance, mitochondrial dysfunction, and hepatic fibrosis [11–13]. In contrast, we have previously reported that an acute bout of exercise activates hepatic mitophagy, the targeted degradation of damaged mitochondria in lysosomes, which is preceded by DRP1-mediated fission and ubiquitin-dependent signaling [14, 15]. Mitochondrial fission is thought to facilitate mitophagy by generating smaller mitochondrial fragments that can be engulfed by autophagosomes and delivered to lysosomes [16]. However, several rodent models of DRP1 deletion show protection against hepatic steatosis, suggesting that DRP1’s role in hepatic metabolism may be context-dependent [12, 17–19]. Thus, it remains unknown whether DRP1-mediated mitochondrial fission is required for acute exercise-induced mitophagy and the beneficial effects of chronic exercise on hepatic steatosis and mitochondrial function. In the current study, we tested the hypothesis that the beneficial effects of exercise on hepatic mitochondrial function and steatosis depend on DRP1-mediated mitophagy. We found that hepatic DRP1 deletion altered mitochondrial quality-control signaling and respiratory function but did not prevent exercise-induced autophagosome-associated protein accumulation in females or reductions in hepatic steatosis in either sex.

## 2. METHODS

### 2.1. Animals

All experimental protocols were approved by the Institutional Animal Care and Use Committee at the University of Kansas Medical Center (KUMC; protocol number 24-11-419). Male and female *Dnm1l*^fl/fl^ (DRP1 floxed) mice were produced as previously described and housed at thermoneutrality (30°C) under a reverse 12h:12h. dark/light cycle [20]. At 12–15 weeks of age, mice were transitioned to a high-fat diet (HFD; D12451; 45% kcal fat, 17% sucrose; Research Diets) for the remainder of the study. After 4 weeks of HFD feeding, mice were randomly assigned to receive an intraperitoneal (IP) injection of either an AAV8-TBG-GFP (Control) or AAV8-TBG-Cre to induce liver-specific DRP1 deletion (LDRP1KO). Experimental intervention began 2 weeks following AAV administration.

### 2.2. Acute Exercise

Leupeptin-induced mitochondrial protein accumulation was assessed as an indirect indicator of mitophagy associated turnover using a lysosomal blockade paired with an acute bout of forced exercise, as previously described [14, 15]. Mice were acclimated to treadmill running 3 days before receiving an IP injection of either 0.9% saline or leupeptin (4 μg/μL; 250 μL total volume). Mice were then randomized into sedentary (Sed) or acute exercise (Ex) groups. Exercise consisted of a single bout of progressive treadmill running starting at 5 m/min, with speed and incline increased every 5–10 minutes until the mice reached exhaustion. Sedentary controls remained on an idle treadmill. Following exercise, mice returned to their home cages without food for 2 hours before tissue collection (**Figure 1A**).

**Figure 1:**
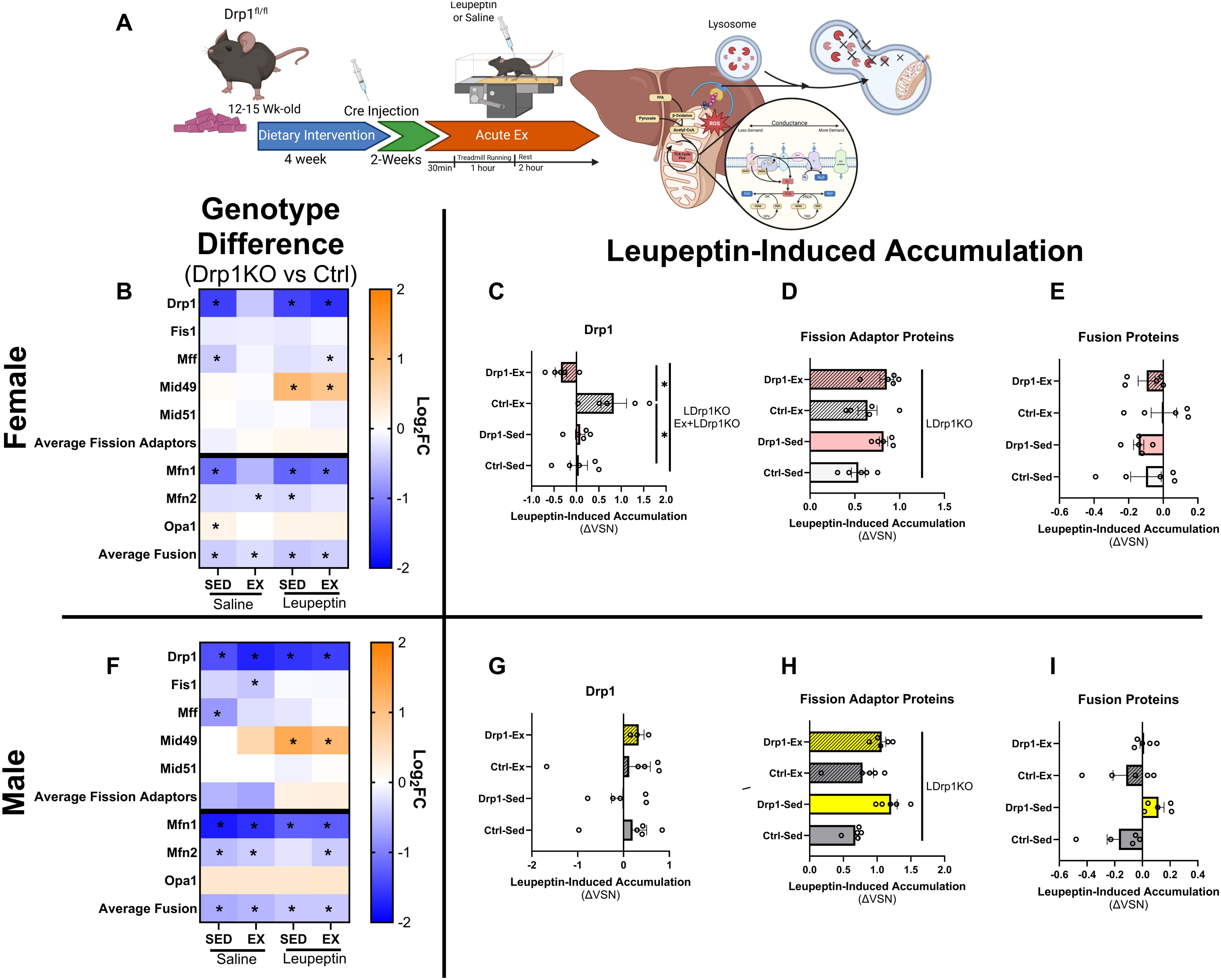
Hepatic DRP1 deletion alters mitochondrial dynamics-associated proteins and their leupeptin-induced accumulation. **A)** Schematic of the acute exercise experimental design. **B**) Female mitochondrial dynamics protein abundance expressed as Log_2_FC (LDRP1KO vs Control). **C**) Female leupeptin-induced DRP1 accumulation **D**) Female mean leupeptin-induced accumulation of mitochondrial fission adaptors (FIS1, MFF, MID49, MID51). **E**) Female mean leupeptin-induced accumulation of mitochondrial fusion proteins (MFN2, MFN1, OPA1). **F**) Male mitochondrial dynamics protein abundance expressed as Log_2_FC (LDRP1KO vs. Control). **G**-I) Male leupeptin-induced accumulation of DRP1, fission adaptors, and fusion proteins, respectively. Leupeptin-induced accumulation (ΔVSN) was calculated as the VSN-transformed protein abundance in each leupeptin treated sample minus the mean abundance of the corresponding saline treated group, matched by sex, genotype, and exercise condition. Data are presented as mean ± SEM (n = 5 per group). LDRP1KO and Ex indicate significant main effects of genotype and exercise, respectively; LDRP1KO x Ex indicates a significant interaction. \**P*<0.05 vs indicated comparisons.

### 2.3. Voluntary Wheel Running

In a separate cohort, mice underwent 6 weeks of voluntary wheel running (VWR). Two weeks following the AAV-mediated DRP1 deletion, mice were single-housed and randomly assigned to sedentary (Sed) or VWR groups with 24-hour wheel access. Food consumption was measured weekly, while body mass and composition were assessed before and after intervention. Running wheels were locked 24 hours before tissue collection.

### 2.4. Body composition analysis

Body composition was determined by quantitative magnetic resonance imaging (qMRI) using an EchoMRI-1100 (EchoMRI, TX). Fat-free mass (FFM) was calculated as the difference between body weight and fat mass (FM).

### 2.5. Indirect calorimetry

Energy metabolism was assessed via Promethion continuous indirect calorimetry metabolic monitoring system (Sable Systems International, NV), as previously described [21–23]. Animals were acclimated in indirect calorimetry cages for 2 days before data collection. Data was collected for 3 days. The rate of energy expenditure (EE) was calculated utilizing a modified Weir equation, EE (kcal/h) = 60 x (0.003941 x VO_2_ + 0.001106 x VCO_2_), with the daily EE calculated as the rate of EE multiplied by 24 hours (per day) and averaged across the 3 days of analysis. Daily RER was calculated by the ratio of CO_2_/O_2_.

### 2.6. Tissue collection

Immediately following euthanasia, blood and liver were collected. The liver was snap-frozen in liquid nitrogen and stored at -80°C. In addition, a small portion of fresh liver tissue was fixed in 10% formalin, embedded in paraffin, and sectioned.

### 2.7. Hepatic Mitochondrial Isolation

Livers were excised, with half of the liver immediately snap frozen in liquid nitrogen and the other used for mitochondrial isolation by differential centrifugation, as previously described [14, 24]. Isolated mitochondria were resuspended in modified MiR05 respiration buffer, and protein concentration was determined using a bicinchoninic acid assay.

### 2.8. Mitochondrial Respiration

Mitochondrial oxygen consumption (*J*O_2_) and H O production were measured simultaneously at 37°C using an Oroboros O2k-Fluorometer, as previously described [14]. Experiments were performed in modified MiR05 buffer supplemented with 2 mM malate, 63.5 μM CoA, and 2.5 mM L-carnitine, utilizing either 10 μM palmitoyl-CoA (PCoA) or 5 mM pyruvate as substrates. Basal (pre-ADP) respiration was recorded before 2.5 mM ADP addition, followed by 10 μM palmitoyl-carnitine or 2 mM glutamate in respective protocols. Succinate (10 mM) was subsequently added, followed by FCCP titration. The coupling control ratio was calculated as 1 − (basal *J*O_2_ / State 3 *J*O_2_).

Mitochondrial conductance was assessed using a creatine kinase (CK) clamp containing creatine monohydrate (5 mM), PCoA (10 μM), palmitoyl-carnitine (10 μM), CK (20 U), and ATP (2.5 mM). Phosphocreatine was titrated from 1 to 21 mM and conductance was determined from the slope of the relationship between ΔG_ATP_ and *J*O_2_, as previously described [25]. Data were analyzed using DatLab7 and restricted to saline-treated cohorts.

### 2.9. Isolated Mitochondrial Proteomics

Liver mitochondrial isolates (100 μg) from the acute exercise study were prepared for proteomics as previously described [14]. Pellets were lysed in RIPA buffer containing protease and phosphatase inhibitors, reduced, alkylated, and purified via chloroform/methanol extraction. Tryptic peptides were separated using an UltiMate 3000 RSLCnano system (Thermo) on an in-line XSelect CSH C18 column (150 x 0.075 mm, Waters) over a 60-minute gradient (Buffer A: 0.1% FA, 0.5% ACN; Buffer B: 0.1% FA, 99.9% ACN). Eluted peptides were analyzed on an Orbitrap Exploris 480 mass spectrometer (Thermo) using data-independent acquisition (DIA). A chromatogram library was assembled using six gas-phase fractions (4 m/z windows), while wide-window DIA acquisitions (385–1,015 m/z) utilized 12 m/z isolation windows with staggered patterns for comprehensive quantification.

### 2.10. Mitochondrial Proteomics Data Analysis

Protein identification and quantification were performed using EncyclopeDIA with an empirically corrected library searched against the UniProt *Mus musculus* database, and data were visualized using Spectronaut (Biognosys). A 1% false discovery rate was applied at both the peptide and protein levels. Protein intensities were assessed for quality using ProteiNorm and normalized using cyclic loess. Differential expression analysis was performed using proteoDA with limma and empirical Bayes moderation. Mitochondrial proteins were identified using the MitoCarta3.0 database. To account for differences in relative mitochondrial protein abundance across samples, protein intensities were mitochondrial-centered by subtracting the median intensity of all MitoCarta-annotated proteins within each sample. To estimate mitophagic flux, leupeptin-induced mitochondrial associated protein accumulation was calculated by subtracting the mean normalized abundance of each protein in the corresponding saline-treated group from its abundance in each individual leupeptin-treated sample. Comparisons were matched by sex, genotype, and exercise condition using VSN-transformed protein intensities. Positive values indicated greater mitochondrial-associated protein abundance following lysosomal inhibition, consistent with protein accumulation during lysosomal blockade. Pathway enrichment analysis was performed using Ingenuity Pathway Analysis (IPA; Qiagen) using log fold changes and P values. Pathway directionality was assessed using IPA-derived Z-scores, with thresholds of ±2.

### 2.11. Measurement of liver triglycerides

Hepatic triglycerides (TAG) were extracted from liver tissue using chloroform:methanol:acetic acid (2:1:0.15 v/v/v), as previously described [26, 27]. Lipid extracts were reconstituted in butanol:Triton X-114 (3:2, v/v), and TAG content was quantified using a commercially available kit (Sigma, TR0100-1KT), and normalized to protein content. Liver sections were stained with hematoxylin and eosin (H&E) to assess hepatic steatosis.

### 2.12. Gene expression analysis

Hepatic RNA was isolated using the RNeasy Mini Kit (Qiagen), reverse-transcribed to cDNA, and analyzed by SYBR Green qPCR, as previously described [23]. Relative mRNA expression of *Tnfa*, *Col1a1*, *Cd68*, and *Cd64* was normalized to *Ppib* and calculated using the 2^−ΔΔCt2^ method relative to the female Ctrl/Sed group.

### 2.13. Statistics

Data are presented as mean ± SEM. Male and female cohorts were analyzed separately using two-way ANOVA to assess the effects of genotype, exercise, and their interaction. Significant effects were followed by Fisher’s least significant difference (LSD) post hoc test. Baseline genotype differences were assessed using unpaired Student t-tests. Outliers were identified using Grubbs’ test (α=0.05). Analyses were performed using SPSS (version 29.0; IBM Corp.) and GraphPad Prism (version 10.0), with significance defined as *P*<0.05.

## 3. RESULTS

### 3.1. An acute bout of exercise recruits DRP1 to mitochondria only in female mice

There were no differences in body weight (BW) or composition between genotypes (**Table 1**). Mitochondrial DRP1 abundance was reduced in LDRP1KO mice (**Figures 1B and 1F**; *P*<0.05). Although the average abundance of mitochondrial fission adaptor proteins was unchanged, MID49 accumulated following leupeptin administration in LDRP1KO mice of both sexes (*P*<0.05). In contrast, mitochondrial fusion protein abundance was reduced in LDRP1KO mice, driven by lower Mitofusin 1 (MFN1) and Mitofusin 2 (MFN2) abundance under both saline- and leupeptin-treated conditions (**Figures 1B and 1F**; *P*<0.05), consistent with a compensatory response to prevent mitochondrial network expansion in the absence of fission [28–30].

**Table 1:** Acute exercise body composition.

|  | **Female** |  | **Male** |  |
|  | **Ctrl** | **LDrp1KO** | **Ctrl** | **LDrp1KO** |
|---|---|---|---|---|
| **Body weight (g)** | 24.84 ± 0.61 | 24.25 ± 0.60 | 34.08 ± 0.70 | 32.02 ± 0.78 |
| **Fat Mass (g)** | 6.46 ± 0.45 | 5.96 ± 0.54 | 9.02 ± 0.57 | 7.93 ± 0.64 |
| **Fat Free Mass (g)** | 18.37 ± 0.24 | 18.29 ± 0.16 | 25.06 ± 0.36 | 24.09 ± 0.42 |

Data are the mean ± SEM

Leupeptin-induced mitochondrial protein accumulation was used to estimate mitophagy associated protein accumulation, as described in the Methods. Positive values indicate greater mitochondrial-associated protein accumulation following lysosomal inhibition, providing an estimate of mitophagic flux. In female mice, exercise increased mitochondrial associated DRP1 accumulation in control mice, but not LDRP1KO (**Figure 1C**; interaction, *P*<0.05), whereas no exercise response was observed in male mice (**Figure 1G**). DRP1 deletion increased the accumulation of mitochondrial fission adaptor proteins independently of exercise (**Figures 1D and 1H**; main effect of genotype). Although exercise increased MFF accumulation in females (**Supplemental Figure 1B**; main effect of exercise), the overall increase in adaptor accumulation in LDRP1KO mice was driven by MID49, regardless of sex or exercise (**Supplemental Figures 1C and 1J**; main effect of genotype). Neither exercise nor hepatic DRP1 deletion altered the accumulation of mitochondrial fusion proteins (**Figures 1D and 1H; Supplemental Figures 1E–G and 1L–N**).

### 3.2. Loss of hepatic DRP1 alters mitophagy-associated signaling without preventing exercise-induced autophagosome-associated protein accumulation in females

We next determined whether hepatic DRP1 deletion altered mitochondrial ubiquitination, mitophagy receptor recruitment, and autophagosome-associated protein accumulation. Under sedentary, saline-treated conditions, LDRP1KO mice exhibited increased mitochondrial-associated P62 (SQSTM1) abundance in both sexes (**Figures 2A and 2G**; *P*<0.05). Following leupeptin administration, mitochondrial-associated ubiquitin abundance was elevated in LDRP1KO mice regardless of exercise (**Figures 2A and 2G**; *P*<0.05). Although ubiquitin-dependent mitophagy receptor abundance was unchanged, ubiquitin-independent mitophagy receptors, including FUNDC1, NIX (BNIP3L), and PHB2, were increased in LDRP1KO mice (**Figures 2A and 2G**; *P*<0.05).

**Figure 2:**
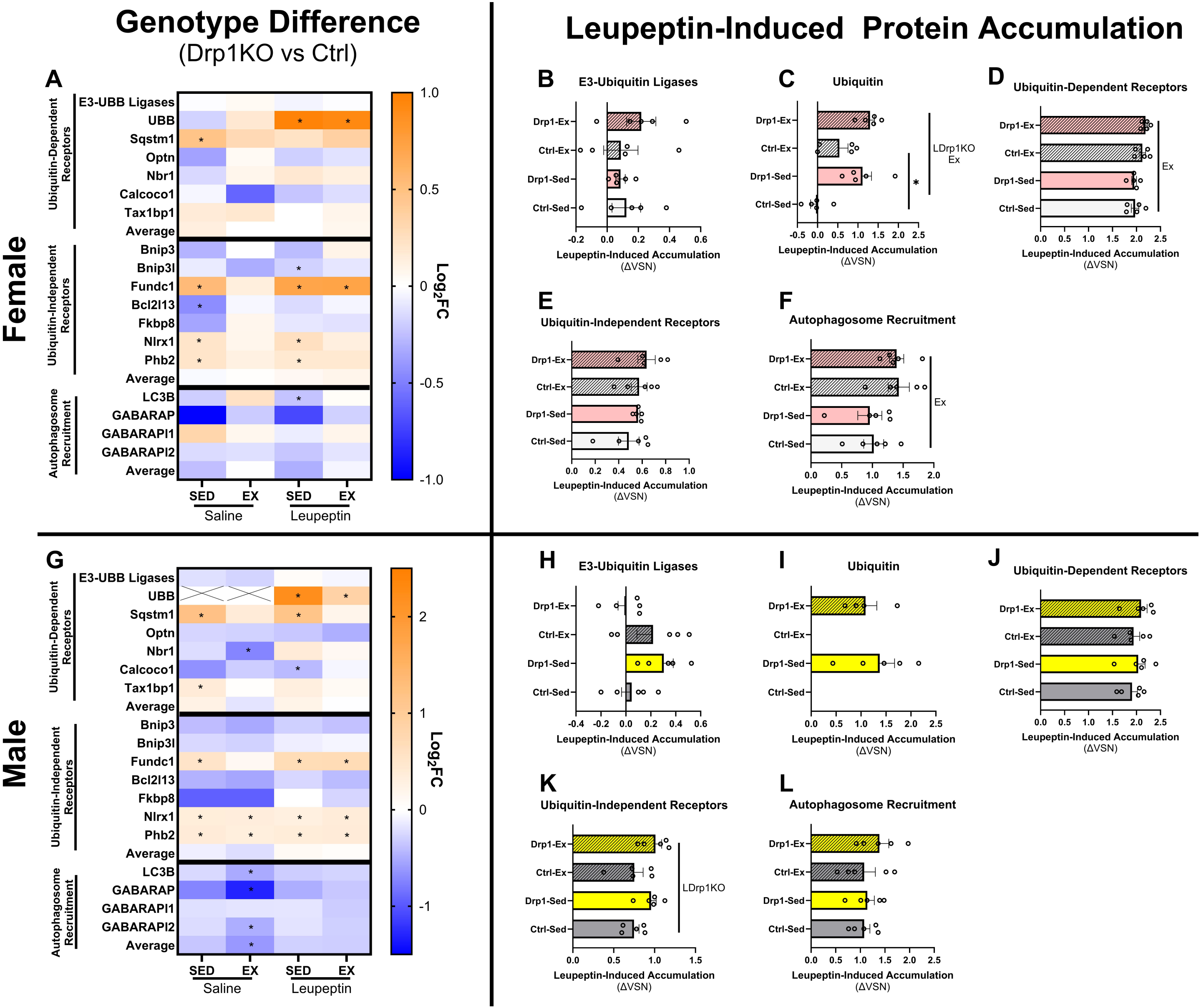
Hepatic DRP1 deletion alters mitochondrial mitophagy associated signaling and autophagosome associated protein accumulation. **A)** Female mitochondrial abundance of E3 ubiquitin ligases, ubiquitin, mitophagy receptros, and autophagosome associated proteins expressed as Log_2_FC (LDRP1KO vs Control). Female leupeptin-induced accumulation of **B)** E3 ubiquitin ligases, **C)** ubiquitin, **D)** ubiquitin-dependent (SQSTM1, OPTN, NBR1, CALCOCO1, TAX1BP1), **E)** ubiquitin-independent receptors (BNIP3, BNIP3L, FUNDC1, BCL2L13, FKBP8, NLRX1, PHB2), and **F)** autophagosome associated proteins (LC3B, GABARAP, GABARAPL1, GABARAPL2). **G**) Male mitochondrial protein abundance expressed as Log_2_FC (LDRP1KO vs Control). H-L) Male leupeptin-induced accumulation of E3 ubiquitin ligases, ubiquitin, ubiquitin-dependent receptors, ubiquitin-independent receptors, and autophagosome-associated proteins, respectively. Leupeptin-induced accumulation (ΔVSN) was calculated as the VSN-transformed protein abundance in each leupeptin treated sample minus the mean abundance of the corresponding saline treated group, matched by sex, genotype, and exercise condition. Data are presented as mean ± SEM (n = 5 per group). LDRP1KO and Ex indicate significant main effects of genotype and exercise, respectively; LDRP1KO x Ex indicates a significant interaction. \**P*<0.05 vs indicated comparisons.

We next examined leupeptin-induced mitochondrial protein accumulation to assess mitophagy-associated protein accumulation. E3 ubiquitin ligase accumulation was unchanged in both sexes (**Figures 2B and 2H**). In females, DRP1 deletion increased ubiquitin accumulation independently of exercise (**Figure 2C**; main effect of genotype), whereas exercise increased ubiquitin accumulation in control mice, but not LDRP1KO mice (interaction, *P*<0.05). Exercise also increased ubiquitin-dependent mitophagy receptor accumulation regardless of genotype (**Figure 2D**; main effect of exercise), primarily driven by NBR1 (**Supplemental Figure 2C**). Ubiquitin-independent receptor accumulation was unchanged (**Figure 2E and Supplemental Figures 3A–G**).

To determine whether upstream changes were accompanied by altered autophagosome association, we examined mitochondrial-associated LC3B abundance and autophagosome associated protein accumulation. Under sedentary conditions, female LDRP1KO mice had reduced mitochondrial-associated LC3B abundance following leupeptin treatment (**Figure 2A**; *P* < 0.05). However, autophagosome associated protein accumulation did not differ between sedentary genotypes (**Figure 2F**). Exercise increased autophagosome associated protein accumulation in females regardless of genotype (**Figure 2F and Supplemental Figures 4A-D**; main effect of exercise).

In males, ubiquitin was undetectable in saline-treated control, preventing calculation of ubiquitin accumulation (**Figure 2I**). Ubiquitin-dependent receptor accumulation was unchanged (**Figure 2J and Supplemental Figures 2F–J**), whereas DRP1 deletion increased ubiquitin-independent receptor accumulation, primarily driven by FKBP8 (**Figure 2K and Supplemental Figure 3L**; main effect of genotype). Although mitochondrial-associated LC3B abundance tended to be reduced in sedentary LDRP1KO males following leupeptin treatment (**Figure 2G**; *P* = 0.074), autophagosome associated protein accumulation was unchanged by exercise or genotype (**Figure 2L and Supplemental Figures 4E–H**). These findings indicate that hepatic DRP1 deletion alters mitochondrial ubiquitination and mitophagy receptor profiles, while the acute exercise induced increase in leupeptin associated autophagosome protein accumulation persist in females regardless of genotype. No comparable exercise induced increase was detected in males.

### 3.3. Deletion of DRP1 remodels the TCA cycle and OXPHOS proteins

Given our previous findings that acute exercise induces rapid remodeling of the hepatic mitochondrial proteome [14], we performed pathway enrichment analysis of mitochondrial proteins from saline-treated groups. Under sedentary conditions, LDRP1KO mice of both sexes exhibited reduction in the abundance of oxidative phosphorylation (OXPHOS), microautophagy, and protein ubiquitination pathways in LDRP1KO mice of both sexes (**Figures 3A and 3D**). Sirtuin signaling was among the downregulated pathways in sedentary male LDRP1KO mice (**Figure 3D**). Following exercise, OXPHOS remained a downregulated in LDRP1KO mice of both sexes (**Figures 3B and 3E**), while protein ubiquitination signaling remained downregulated in males (**Figure 3E**).

**Figure 3:**
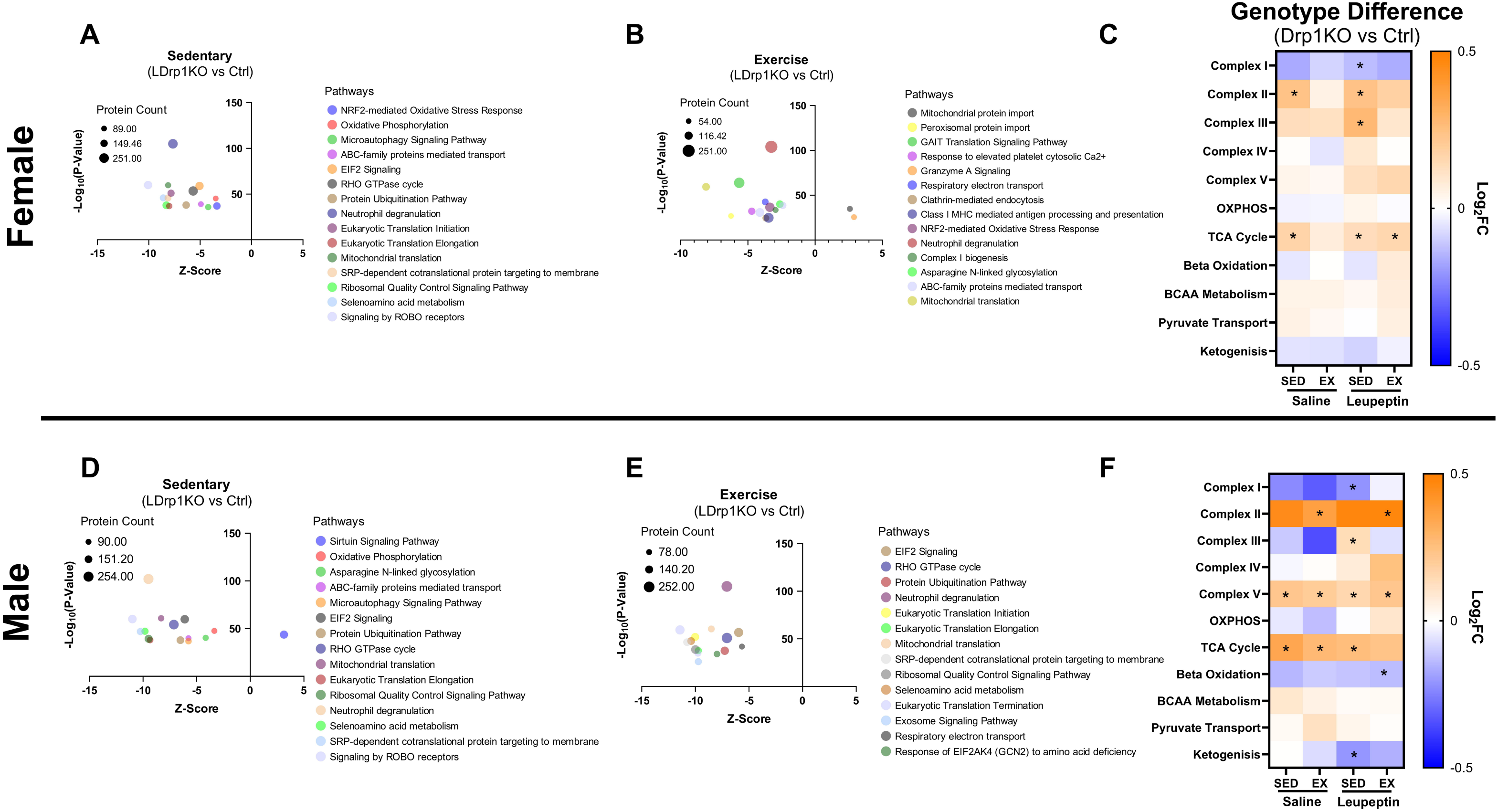
Hepatic DRP1 deletion alters mitochondrial pathway enrichment and metabolic protein abundance. Top 15 pathways by Ingenuity Pathway Analysis in saline-treated female LDRP1KO mice compared with controls under **A)** sedentary and **B)** acute exercise conditions. **C)** Female mitochondrial metabolic protein abundance expressed as mean Log_2_FC (LDRP1KO vs Control). Top 15 pathways by Ingenuity Pathway Analysis in saline-treated male LDRP1KO mice compared with controls under **D)** sedentary and **E)** acute exercise conditions. **F)** Male mitochondrial metabolic protein abundance expressed as mean Log_2_FC (LDRP1KO vs Control). n=5 per group \**P*<0.05 vs. the indicated group.

To further characterize mitochondrial metabolic remodeling, we examined the relative abundance of respiratory complex and metabolic pathway proteins. Complex I protein abundance tended to be lower in LDRP1KO mice of both sexes, with significant reductions under sedentary, leupeptin-treated conditions (**Figures 3C and 3F**; *P*<0.05). In contrast, Complex II and TCA cycle protein abundance were increased in LDRP1KO mice of both sexes, with significant differences across several treatment conditions (**Figures 3C and 3F**; *P*<0.05). Complex V protein abundance was also increased in male LDRP1KO mice across all conditions (**Figure 3F**; *P* < 0.05). No consistent genotype-associated changes were observed in proteins involved in β-oxidation, branched-chain amino acid metabolism, or pyruvate transport (**Figure 3F**). Collectively, these findings indicate that hepatic DRP1 deletion remodels the mitochondrial metabolic proteome, characterized by reduced Complex I and increased Complex II and TCA cycle protein abundance.

### 3.4. Loss of hepatic DRP1 alters mitochondrial respiratory coupling and energetic conductance

To determine the functional consequences of hepatic DRP1 deletion, we performed high-resolution respirometry using palmitoyl-CoA (PCoA)-supported respiration. In females, basal respiration was elevated in LDRP1KO mice (**Figure 4A**; main effect of genotype), whereas State 3 respiration and the ADP-dependent respiration (State 3 − basal) were unchanged (**Figures 4B and 4C**). In males, basal and State 3 respiration were increased (**Figures 4H and 4I**; main effect of genotype), while ADP-dependent respiration was unchanged (**Figure 4J**). DRP1 deletion reduced the coupling control ratio in both sexes (**Figures 4D and 4K**; main effect of genotype), without altering maximal respiratory capacity, substrate-supported respiration, and basal H O emission (**Figures 4E and 4L and Supplemental Figures 5A–D)**

**Figure 4:**
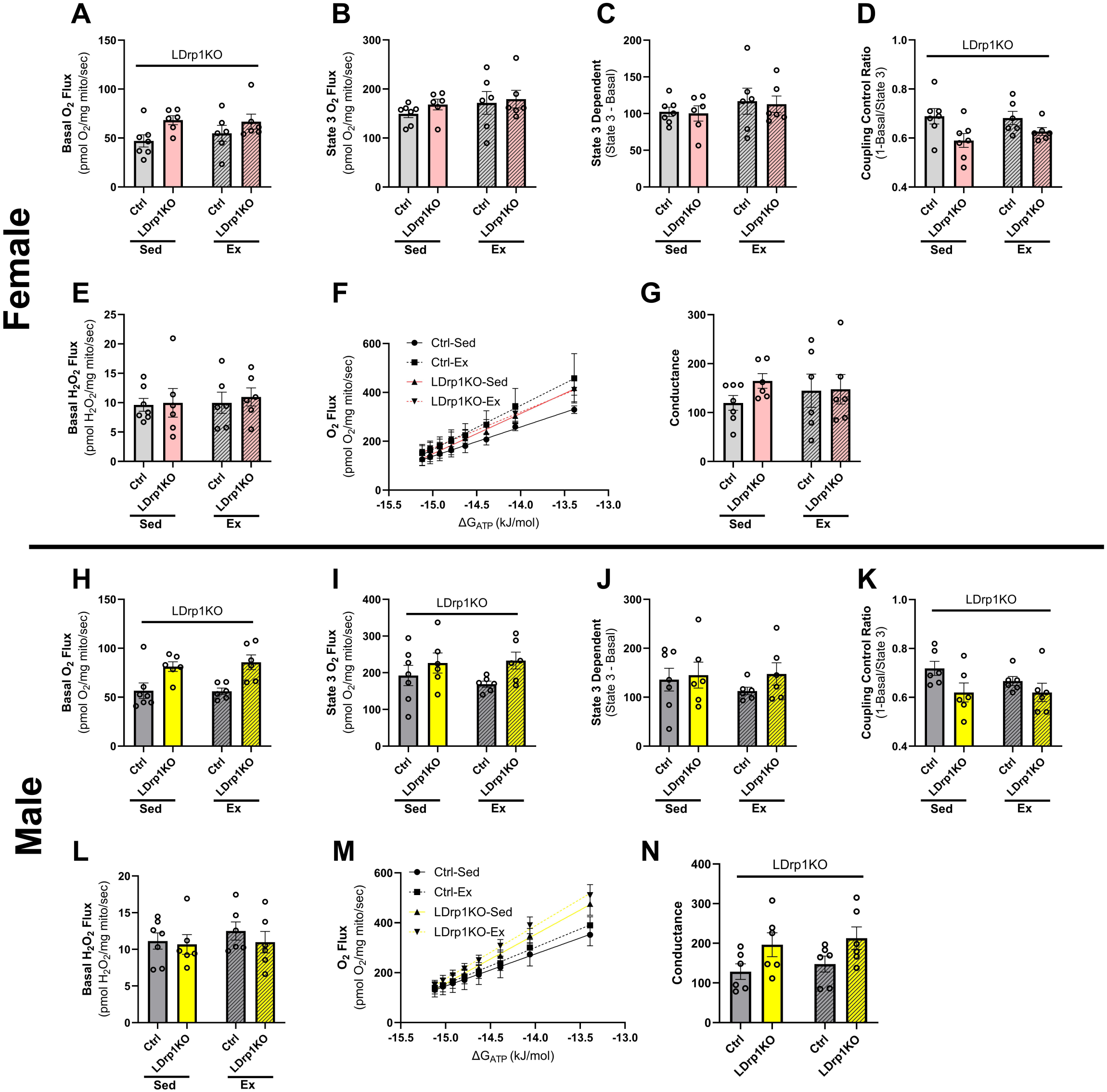
Hepatic DRP1 deletion alters mitochondrial respiratory coupling and energetic conductance. Female palmitoyl-CoA (PCoA) supports respiration measured in **A**) basal respiration, **B**) State 3 (ADP-stimulated), **C**) ADP-dependent respiration (State 3-Basal), **D**) coupling control ratio (1-Basal/State3), and **E**) PCoA basal H_2_O_2_ emission. **F**) Female mitochondrial oxygen consumption across ATP free-energy states (ΔG_ATP_) during the creatine kinase (CK) energetic clamp. **G**) Female mitochondrial conductance. Male PCoA-supported mitochondrial **H**) basal respiration, **I**) State 3 respiration, **J**) ADP-dependent respiration, **K**) coupling control ratio, and **L**) basal H_2_O_2_ emission. **M**) Male mitochondrial respiration across ΔG_ATP_ during CK clamp. **N**) Male mitochondrial conductance. Data presented as mean ± SEM (n = 6-7 per group). LDRP1KO indicates a significant main effect of genotype (*P*<0.05)

To assess mitochondrial responsiveness to ATP demand, we used a creatine kinase (CK) energetic clamp to measure respiration across a range of ATP free energies (ΔG_ATP_). Mitochondrial conductance was unchanged in female LDRP1KO mice (**Figures 4F and 4G**) but increased in male LDRP1KO mice (**Figures 4M and 4N**; main effect of genotype). Together, these findings demonstrate that hepatic DRP1 deletion alters mitochondrial respiratory coupling in both sexes, while increasing mitochondrial energetic conductance in males, despite preserved maximal respiratory capacity.

### 3.5. Voluntary wheel running improves body composition and increases energy expenditure independent of hepatic DRP1

To determine whether chronic exercise could modify the effect of hepatic DRP1 deletion, mice underwent 6 weeks of VWR (**Figure 5A**). In female mice, VWR reduced fat mass (FM) and increased fat-free mass (FFM) regardless of genotype (**Table 2**; main effect of VWR). Similarly, VWR attenuated FM and body weight gain in male mice (**Table 3**; main effect of VWR). Food intake and daily energy expenditure increased with VWR in both sexes (**Table 2 and 3**; main effect of VWR). Average daily running distance did not differ between genotypes in either sex.

**Figure 5:**
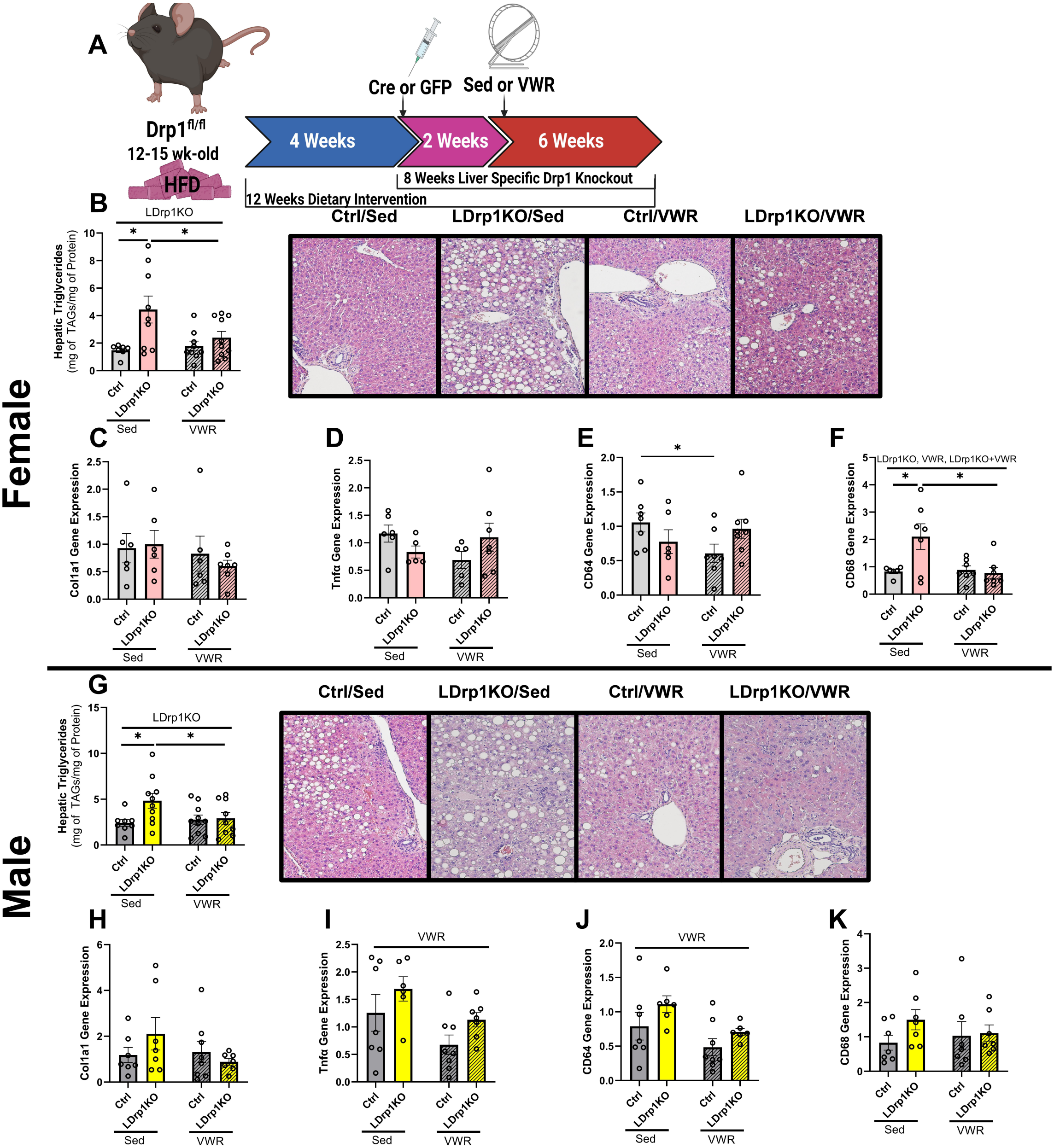
Voluntary wheel running reduces hepatic triglyceride accumulation despite hepatic DRP1 deletion. **A**) Schematic of the chronic voluntary wheel running (VWR) experimental design. **B**) Female hepatic triglyceride (TAGs) content and representative hematoxylin and eosin-stained liver sections. Female hepatic gene expression of **C**) *Col1a1*, **D**) *Tnfa*, **E**) *CD68*, and **F**) *CD64*. **G**) Male hepatic TAG content and representative H&E-stained liver sections. Male hepatic gene expression of **H**) *Col1a1*, **I**) *Tnfa*, **J**) *CD68*, and **K**) *CD64*. Data presented as mean ± SEM (n = 7-10 per group). LDRP1KO and VWR indicate significant main effects of genotype and exercise, respectively; LDRP1KO × VWR indicates a significant interaction. P < 0.05 for indicated comparisons.

**Table 2:** Female voluntary wheel running body composition and energy expenditure.

|  | **Female** |  |  |  | **P – Value** |  |  |
|  | **WT/SED** | **WT/VWR** | **LDrp1/SED** | **LDrp1/VWR** | **Genotype** | **VWR** | **Genotype x VWR** |
|---|---|---|---|---|---|---|---|
| **Pre-VWR BW (g)** | 23.51 ± 0.9 | 23.94 ± 1.1 | 23.14 ± 0.8 | 23.08 ± 1.2 | 0.552 | 0.859 | 0.810 |
| **Final BW (g)** | 24.00 ± 0.9 | 23.86 ± 0.9 | 24.53 ± 1.2 | 22.61 ± 0.6 | 0.705 | 0.276 | 0.347 |
| **Δ BW (%)** | 2.17 ± 1.9 | 0.24 ± 2.8 | 5.78 ± 2.7 | -0.99 ± 2.6 | 0.647 | 0.101 | 0.355 |
| **Pre-VWR FM (g)** | 5.29 ± 0.8 | 5.40 ± 0.9 | 4.85 ± 0.6 | 5.00 ± 1.2 | 0.652 | 0.888 | 0.981 |
| **Final FM (g)** | 5.69 ± 0.7 | 4.13 ± 0.6 | 5.52 ± 1.0 | 3.30 ± 0.6 | 0.505 | **0.015** | 0.655 |
| **Δ FM (%)** | 12.67 ± 9.6 | -17.17 ± 9.3 | 9.39 ± 8.9 | -25.37 ± 6.4 | 0.506 | **0.001** | 0.775 |
| **Pre-VWR FFM (g)** | 18.22 ± 0.3 | 18.54 ± 0.3 | 18.29 ± 0.3 | 18.07 ± 0.2 | 0.485 | 0.851 | 0.334 |
| **Final FFM (g)** | 18.60 ± 0.2 | 19.76 ± 0.4 | 18.91 ± 0.4 | 19.20 ± 0.2 | 0.685 | **0.023** | 0.160 |
| **Δ FFM (%)** | 2.17 ± 0.9 | 6.53 ± 1.1 | 3.42 ± 1.5 | 6.31 ± 1.3 | 0.680 | **0.007** | 0.561 |
| **Food Consumption<br>(g per day)** | 1.78 ± 0.09 | 2.22 ± 0.05 | 1.77 ± 0.7 | 2.27 ± 0.05 | 0.852 | **0.001** | 0.627 |
| **Average Distance Ran<br>(KM per day)** | - | 7.54 ± 0.4 | - | 7.86 ± 0.6 | 0.671 | - | - |
| **Daily Energy Expenditure (kcals)** | 7.40 ± 0.3 | 9.08 ± 0.6 | 7.72 ± 0.2 | 9.43 ± 0.6 | 0.446 | **0.001** | 0.969 |
| **Daily Average RER<br>(VCO<sub>2</sub>/VO<sub>2</sub>)** | 0.81 ± 0.01 | 0.79 ± 0.02 | 0.81 ± 0.01 | 0.80 ± 0.01 | 0.702 | 0.163 | 0.501 |

Data are the mean ± SEM

**Table 3:** Male voluntary wheel running body composition and energy expenditure.

|  | **Male** |  |  |  | **P – Value** |  |  |
|  | **WT/SED** | **WT/VWR** | **LDrp1/SED** | **LDrp1/VWR** | **Genotype** | **VWR** | **Genotype x VWR** |
|---|---|---|---|---|---|---|---|
| **Pre-VWR BW (g)** | 32.74 ± 1.3 | 33.41 ± 1.1 | 32.99 ± 1.0 | 34.11 ± 1.1 | 0.678 | 0.435 | 0.842 |
| **Final BW (g)** | 34.44 ± 1.7 | 33.72 ± 1.3 | 34.78 ± 1.4 | 33.06 ± 1.5 | 0.911 | 0.419 | 0.743 |
| **Δ BW (%)** | 4.97 ± 2.2 | 0.22 ± 1.7 | 5.21 ± 2.0 | -3.21 ± 2.7 | 0.467 | **0.004** | 0.403 |
| **Pre-VWR FM (g)** | 8.95 ± 1.0 | 9.71 ± 1.0 | 8.99 ± 1.0 | 9.57 ± 1.0 | 0.960 | 0.503 | 0.929 |
| **Final FM (g)** | 10.72 ± 1.2 | 9.40 ± 1.0 | 10.30 ± 1.1 | 8.29 ± 1.2 | 0.509 | 0.157 | 0.766 |
| **Δ FM (%)** | 20.91 ± 5.0 | -1.77 ± 6.4 | 17.60 ± 8.0 | -13.96 ± 9.3 | 0.306 | **0.001** | 0.556 |
| **Pre-VWR FFM (g)** | 23.79 ± 0.3 | 23.96 ± 0.5 | 24.00 ± 0.4 | 24.54 ± 0.4 | 0.335 | 0.384 | 0.644 |
| **Final FFM (g)** | 23.67 ± 0.5 | 24.55 ± 0.3 | 24.48 ± 0.4 | 24.79 ± 0.4 | 0.175 | 0.128 | 0.463 |
| **Δ FFM (%)** | -0.54 ± 1.3 | 2.61 ± 1.3 | 2.06 ± 1.2 | 1.10 ± 0.9 | 0.643 | 0.353 | 0.087 |
| **Food Consumption<br>(g per day)** | 1.99 ± 0.1 | 2.61 ± 0.1 | 2.04 ± 0.1 | 2.59 ± 0.1 | 0.855 | **0.001** | 0.660 |
| **Average Distance Ran<br>(KM per day)** | - | 8.14 ± 1.1 | - | 7.48 ± 0.7 | 0.639 | - | - |
| **Daily Energy Expenditure (kcals)** | 7.78 ± 0.2 | 9.56 ± 0.3 | 8.28 ± 0.2 | 9.92 ± 0.8 | 0.374 | **0.002** | 0.886 |
| **Daily Average RER<br>(VCO<sub>2</sub>/VO<sub>2</sub>)** | 0.85 ± 0.01 | 0.83 ± 0.01 | 0.82 ± 0.01 | 0.81 ± 0.01 | 0.111 | 0.218 | 0.510 |

Data are the mean ± SEM

### 3.6. Chronic exercise reduces hepatic steatosis despite hepatic DRP1 deletion

Hepatic triglyceride (TAG) content was elevated in LDRP1KO mice of both sexes (**Figures 5B and 5G**; main effect of genotype), with greater TAG accumulation in sedentary LDRP1KO mice compared with sedentary controls (*P* <0.05), consistent with H&E staining. Despite this increase, VWR reduced hepatic TAG content in LDRP1KO mice of both sexes (*P*<0.05).

We next assessed markers of hepatic fibrosis and inflammation. *Col1a1* expression was unchanged by genotype or exercise in either sex (**Figures 5C and 5H**). In females, DRP1 deletion increased *Cd68* expression, whereas VWR reduced it (**Figure 5F**; main effect of genotype and exercise), without altering *Tnf*α or *Cd64* expression (**Figures 5D and 5E**). In males, DRP1 deletion did not alter the measured inflammatory gene expression, whereas VWR reduced *Tnf*α and *Cd64* expression (**Figures 5I and 5J**; main effect of exercise), without affecting *Cd68* (**Figure 5K**). These findings demonstrate that chronic exercise reduces hepatic TAG accumulation despite DRP1 deletion, accompanied by sex-specific reductions in inflammatory gene expression.

### 3.7. Chronic hepatic DRP1 deletion alters mitochondrial respiration and increases H_2_O_2_ emissions in males

To determine whether exercise-mediated improvements in hepatic steatosis were accompanied by changes in mitochondrial function, we assessed respiration and H O emission in isolated liver mitochondria. PCoA-supported basal and State 3 respiration and coupling control ratio were unchanged by genotype or exercise in either sex (**Figures 6A–C and 6L–N**). Basal H O emission was unchanged in females (**Figure 6D**), but increased in male LDRP1KO mice regardless of exercise status (**Figure 6O**; main effect of genotype).

**Figure 6:**
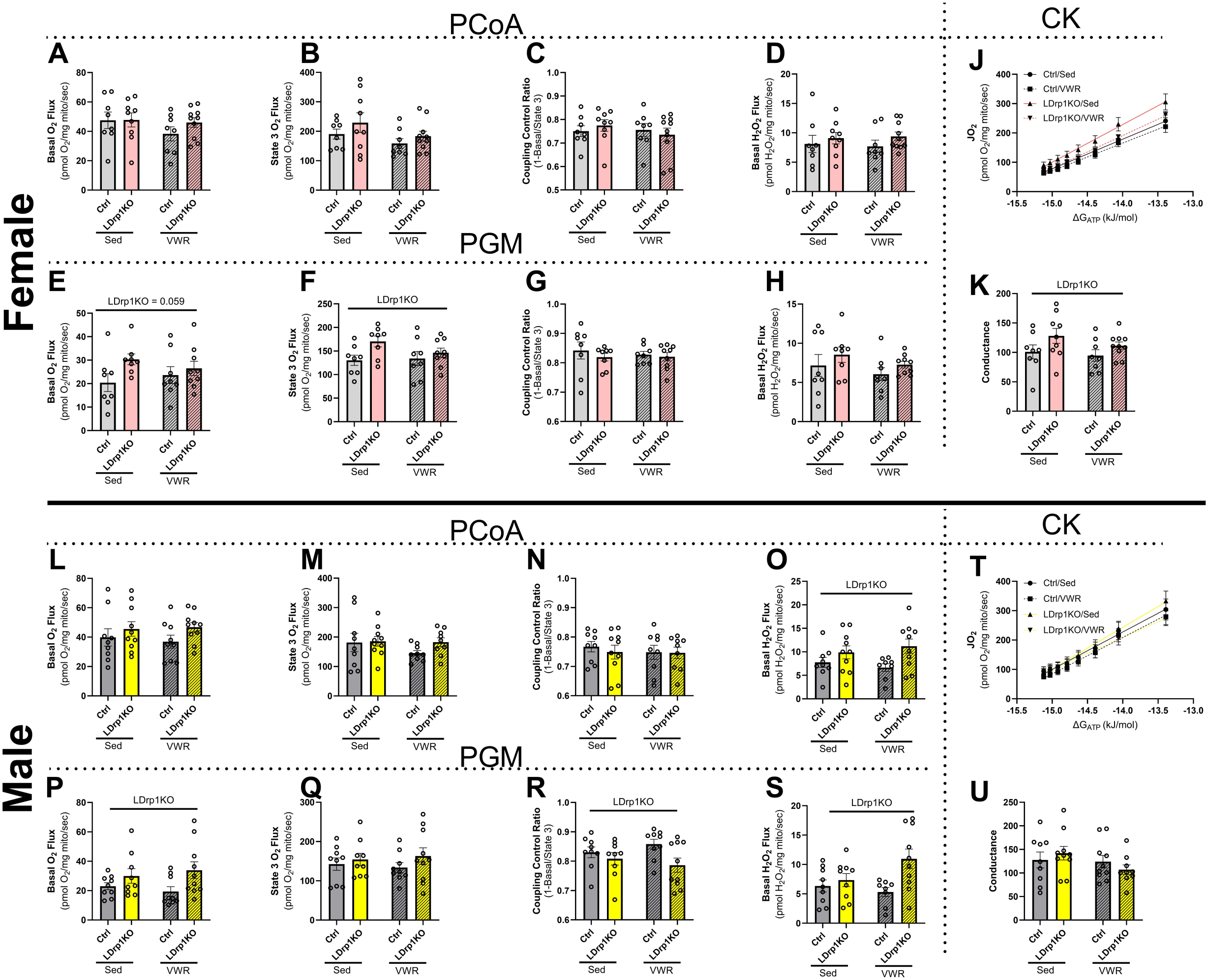
Chronic hepatic DRP1 deletion produced sex and substrate dependent alterations in mitochondrial respiration and H_2_O_2_ emission. Female palmitoyl-CoA (PCoA) supported mitochondrial **A**) basal respiration, **B**) State 3 (ADP-stimulated) respiration, coupling control ratio (1-Basal/State3), and **D**) basal H_2_O_2_ emission. Female pyruvate, glutamate, and malate (PGM) supported mitochondrial **E**) basal respiration, **F)** State 3 respiration, coupling control ratio, and **H**) basal H_2_O_2_ emission. **J**) Female mitochondrial oxygen consumption across ATP free-energy states (ΔG_ATP_) during the creatine kinase (CK) energetic clamp. **K**) Female mitochondrial conductance. Male PCoA supported mitochondrial **L**) basal respiration, **M**) State 3 respiration, **N**) coupling control ratio, and **O**) basal H_2_O_2_ emission. Male PGM supported mitochondrial **P)** basal respiration, **Q)** State 3 respiration, **R**) coupling control ratio, and **S**) basal H_2_O_2_ emission. **T**) Male mitochondrial respiration across ΔG_ATP_ during CK clamp. **U**) Male mitochondrial conductance. n=7-10 per group. Data are presented as mean ± SEM (n = 7–10 per group). LDRP1KO indicates a significant main effect of genotype (*P*<0.05).

We next assessed respiration supported by pyruvate, glutamate, and malate (PGM). In females, DRP1 deletion tended to increase basal respiration (**Figure 6E**; *P*=0.059) and increased State 3 respiration (**Figure 6F**; main effect of genotype), without altering coupling control ratio or basal H O emission (**Figures 6G and 6H**). In males, DRP1 deletion increased basal respiration (**Figure 6P**; main effect of genotype), while State 3 respiration was unchanged (**Figure 6Q**). Consequently, coupling control ratio was reduced and H O emission increased in male LDRP1KO mice (**Figure 6R and 6S**; main effect of genotype).

Using the CK energetic clamp, mitochondrial conductance was increased in female LDRP1KO mice (**Figures 6J and 6K**; main effect of genotype) but unchanged in males (**Figures 6T and 6U**). Collectively, chronic hepatic DRP1 deletion produced sex and substate dependent alterations in mitochondrial respiratory function, including increased PGM-supported respiration and energetic conductance in females and reduced coupling control and increase H_2_O_2_ emission in males. These alterations persisted despite exercise mediated reduction in hepatic TAG accumulation.

## 4. DISCUSSION

Exercise is a well-established non-pharmacological intervention for MASLD and MASH, as even modest increases in physical activity reduce hepatic lipid content independent of obesity or weight loss, although the underlying mechanisms remain incompletely defined [6, 31, 32]. We and others have reported that regular exercise enhances mitochondrial function, including improvements in mitochondrial morphology, increased hepatic fatty acid oxidation, enhanced coupling efficiency, reduced mitochondrial H_2_O_2_ emission, and significant adaptations in the mitochondrial proteome [7, 8, 10, 33, 34]. Furthermore, we have previously demonstrated that an acute bout of exercise in female mice induces activation of DRP1 and ubiquitin-mediated mitophagy in the liver, suggesting that mitochondrial turnover contributes to the hepatic mitochondrial adaptations induced by chronic exercise [14, 15]. In the current study, we tested whether DRP1-mediated mitochondrial fission is required for acute exercise-induced mitophagy and whether hepatic DRP1 is necessary for the beneficial effects of chronic exercise on hepatic steatosis and mitochondrial function. We found that hepatic DRP1 deletion altered mitophagy-associated signaling and mitochondrial respiratory function, with sex-specific differences in the response to acute exercise. Despite these changes, chronic exercise reduced hepatic TAG accumulation in both sexes without normalizing mitochondrial respiratory function. These findings demonstrate that hepatic DRP1 is not required for exercise-induced reductions in hepatic steatosis, suggesting that the beneficial effects of exercise can occur despite persistent alterations in mitochondrial quality control and respiratory function.

We have previously shown that exercise promotes DRP1 recruitment and the accumulation of ubiquitin, autophagy adaptors, and cargo receptors on liver mitochondria in female mice [14, 15]. Consistent with this, acute exercise increased mitochondrial DRP1, ubiquitin, ubiquitin-dependent receptors, and autophagosome-associated proteins in control females. In both sexes, loss of DRP1 increased mitochondrial ubiquitin and P62 under sedentary conditions, while mitochondria-associated LC3B abundance under leupeptin was reduced despite preserved autophagosome-associated flux. P62- and ubiquitin-positive mitochondria with enlarged morphology also accumulate in MASLD models, and restoring mitochondrial size through Opa1 deletion, which promotes fragmentation, reduces these mitochondria and improves liver pathology [2, 13]. These observations raise the possibility that the elongated mitochondria associated with DRP1 loss may limit autophagosome engulfment, whereas exercise-induced DRP1 recruitment may generate mitochondrial fragments more suitable for engulfment, consistent with evidence that DRP1 overexpression enhances mitophagy under mitochondrial stress [35, 36]. Despite this proposed role from mitochondrial fission, exercise increased autophagosome-associated protein accumulation in female LDRP1KO mice without a corresponding increase in ubiquitin accumulation. This suggests that the exercise induced association of autophagosome proteins with mitochondria can be maintained despite DRP1 loss, potentially through compensatory mechanism that facilitate mitochondrial turnover. In contrast, exercise did not increase autophagosome-associated flux in males of either genotype. This sex-dependent response parallels our previous finding that ovariectomy attenuates exercise induced hepatic DRP1 recruitment and mitophagy associated signaling in females [14], raising the possibility that ovarian hormones contribute to the regulation of this response. However, whether estrogen or other sex-dependent mechanism account for these difference remains unknown.

Hepatic mitochondrial function in MASLD is characterized by increased mitochondrial oxidation and TCA cycle flux [1]. During disease progression, HFD feeding can further increase β-oxidation, mitochondrial respiration, and TCA cycle metabolism while reducing the respiratory control ratio (RCR) [37]. This increase in mitochondrial metabolism is associated with increased hepatic gluconeogenesis and H_2_O_2_ emission, suggesting that elevated substrate oxidation may contribute to mitochondrial dysfunction and liver injury [2, 38]. Consistent with these findings, the current study observed that the hepatic DRP1 deletion increased basal fatty acid-supported respiration and reduced the coupling control ratio, resembling mitochondrial alterations reported in obesity and early MASLD [3]. In contrast, progression to MASH in humans is associated with reduced fatty acid oxidation, impaired respiratory capacity, increased mitochondrial H_2_O_2_ emission, and structural abnormalities [2, 3]. Reduced DRP1 activity has also been reported during disease progression [2]. Although prolonged hepatic DRP1 deletion did not impair maximal respiratory capacity in the current study, it increased mitochondrial H_2_O_2_ emission in males, resembling one aspect of mitochondrial dysfunction associated with more advanced liver disease. Furthermore, previous studies have demonstrated that prolonged hepatic DRP1 deletion reduces the activities of respiratory complexes I, II, and IV [12], suggesting that sustained loss of DRP1 may progressively compromise mitochondrial function. Together, these findings suggest that hepatic DRP1 deletion produces respiratory alterations resembling early MASLD, while prolonged deficiency may contribute to additional mitochondrial abnormalities associated with disease progression.

Chronic exercise via VWR reduced hepatic TAG accumulation despite mitochondrial dysfunction associated with DRP1 deletion. These findings suggest that the beneficial effects of exercise on hepatic steatosis do not require normalization of DRP1-dependent mitochondrial function. This may be related to an apparent paradox in which both exercise and MASLD increase hepatic mitochondrial metabolism despite their divergent physiological outcomes. An important distinction is that exercise increases whole-body energy demand, promoting hepatic gluconeogenesis and TCA cycle metabolism to support peripheral fuel requirements [39, 40], along with ketone production [41, 42] and cholesterol catabolism through bile acid synthesis [43]. In contrast, MASLD and obesity promote excess substrate delivery, resulting in increased mitochondrial metabolism without a corresponding increase in energy demand. Thus, exercise may exert a metabolic “pull” through increased substrate utilization, whereas MASLD promotes a substrate-driven “push” that favors lipid accumulation. In the current study, the increased basal respiration observed following hepatic DRP1 deletion may facilitate NADH oxidation and NAD regeneration, supporting continued TCA cycle flux, as observed in humans with MASLD [44]. Under conditions of excess substrate availability, this increased oxidative metabolism may contribute to the generation of citrate-derived acetyl-CoA for *de novo* lipogenesis and hepatic TAG accumulation. In contrast, exercise-induced increases in energy demand may redirect hepatic carbon metabolism toward gluconeogenesis and peripheral fuel production, reducing substrate availability for hepatic lipid accumulation. Although these pathways were not directly measured, this proposed shift in substrate utilization may explain why exercise reduces hepatic TAG despite persistent alterations in mitochondrial respiratory function.

Interestingly, prior studies reported that hepatic DRP1 deletion reduces body fat mass, improves glycemic control, and decreases hepatic TAG accumulation, suggesting that DRP1 inhibition might be a viable therapeutic target [12, 17, 18]. Additionally, expression of a dominant-negative DRP1 mutant (K38A) prevents TAG accumulation without altering body weight [19]. In contrast, the current study demonstrates that loss of hepatic DRP1 increases TAG accumulation in both sedentary female and male mice. Prior studies reporting protection from hepatic steatosis following DRP1 inhibition were conducted at standard housing temperatures, whereas the current study was performed under thermoneutral conditions. Because thermoneutral housing reduces thermogenic energy demand and exacerbates diet-induced hepatic steatosis, housing temperature may contribute to the differing metabolic consequences of DRP1 loss across studies [8, 45, 46]. Consistent with a role for energetic demand, VWR increased energy expenditure and reduced hepatic TAG accumulation in LDRP1KO mice despite persistent mitochondrial abnormalities. These findings raise the possibility that whole-body energy demand modifies the metabolic consequences of impaired mitochondrial dynamics.

This study is not without limitations. Since a low-fat diet (LFD) control group was not evaluated, we cannot determine if the observed DRP1-dependent mitophagy program is a fundamental physiological requirement of exercise or a specific adaptation triggered by baseline metabolic stress. Furthermore, while mitochondrial proteomics indicated alterations in mitophagic signaling and cargo accumulation, future studies using lysosomal isolation or pH-sensitive fluorescent reporters could provide further confirmation of the final degradative steps. Additionally, *in vivo* stable isotope tracer studies will be needed to determine whether exercise-induced rescue of hepatic steatosis in LDRP1KO mice is driven by altered carbon partitioning. The acute nature of our mitophagy flux analysis (3 hours post-leupeptin) also represents a specific snapshot; it remains possible that compensatory turnover occurs at later time points post-exercise. Finally, while our data revealed a striking sexual dimorphism in the stress response to hepatic DRP1 loss, the underlying hormonal or genetic drivers of these divergent phenotypes remain to be determined.

In conclusion, this study demonstrates that hepatic DRP1 deletion alters mitochondrial quality control signaling and respiratory function without preventing the beneficial effects of exercise on hepatic steatosis. Acute exercise increased leupeptin induced autophagosome associated protein accumulation in female mice despite DRP1 deletion, whereas no comparable response in males. Furthermore, chronic exercise reduced hepatic TAG accumulation in both sexes despite mitochondrial respiratory abnormalities. Together, these findings suggest that exercise mediated reduction in hepatic steatosis does not require restoration of DRP1 dependent mitochondrial function and highlight the need to determine whether altered substrate utilization and carbon partitioning contribute to these benefits.

## ABBREVIATIONS

BCAA: Branched-chain amino acids
CK: Creatine kinase
DIA: Data-independent acquisition
DRP1: Dynamin-related protein 1
EE: Energy expenditure
FAO: Fatty acid oxidation
FM: Fat mass
FFM: Fat-free mass
IPA: Ingenuity Pathway Analysis
LDRPKO: Liver specific DRP1 knockout
MASLD: Metabolic dysfunction-associated steatotic liver disease
MASH: Metabolic dysfunction-associated steatohepatitis
MFN1: Mitofusin 1
MFN2: Mitofusin 2
OXPHOS: Oxidative phosphorylation
PCoA: Palmitoyl-CoA
PGM: Pyruvate, glutamate and malate
RER: Respiratory exchange ratio
SED: Sedentary
TAG: Triglycerides
TCA: Tricarboxylic acid
VWR: Voluntary wheel running
VSN: variance stabilization normalization

## ACKNOWLEDGEMENTS

We would like to acknowledge Dr. Samuel G. Mackintosh and Dr. Stephanie Byrum at The University of Arkansas Medical Campus Proteomics Core (NIH R24GM137786 and P20GM121293) for their contribution to the proteomics analysis.

## DATA AVAILABLITY

The authors declare that all data supporting the findings described in this paper are available in the article and in the Supplementary Information and from the corresponding author upon reasonable request.

## CRediT

**BAK:** Writing – Original Draft, Conceptualization, Formal Analysis, Investigation, Data Curation, Project Administration. **EF:** Writing-Review and Editing, Formal Analysis, Investigation, Data Curation, Project Administration. **SFS**: Writing – Review and Editing, Data Curation, Investigation. **MC:** Data Curation, Investigation. **FBB:** Data Curation. **JA:** Data Curation. **HS:** Writing-Editing and Review, Methodology. **WXD:** Writing – Editing and Review, Conceptualization, Methodology. **SB:** Writing-Review and editing, Conceptualization. **JT:** Conceptualization, Funding Acquisition, Methodology, Supervision, Writing-Review and editing.

---

**Supplemental Figure 1:**
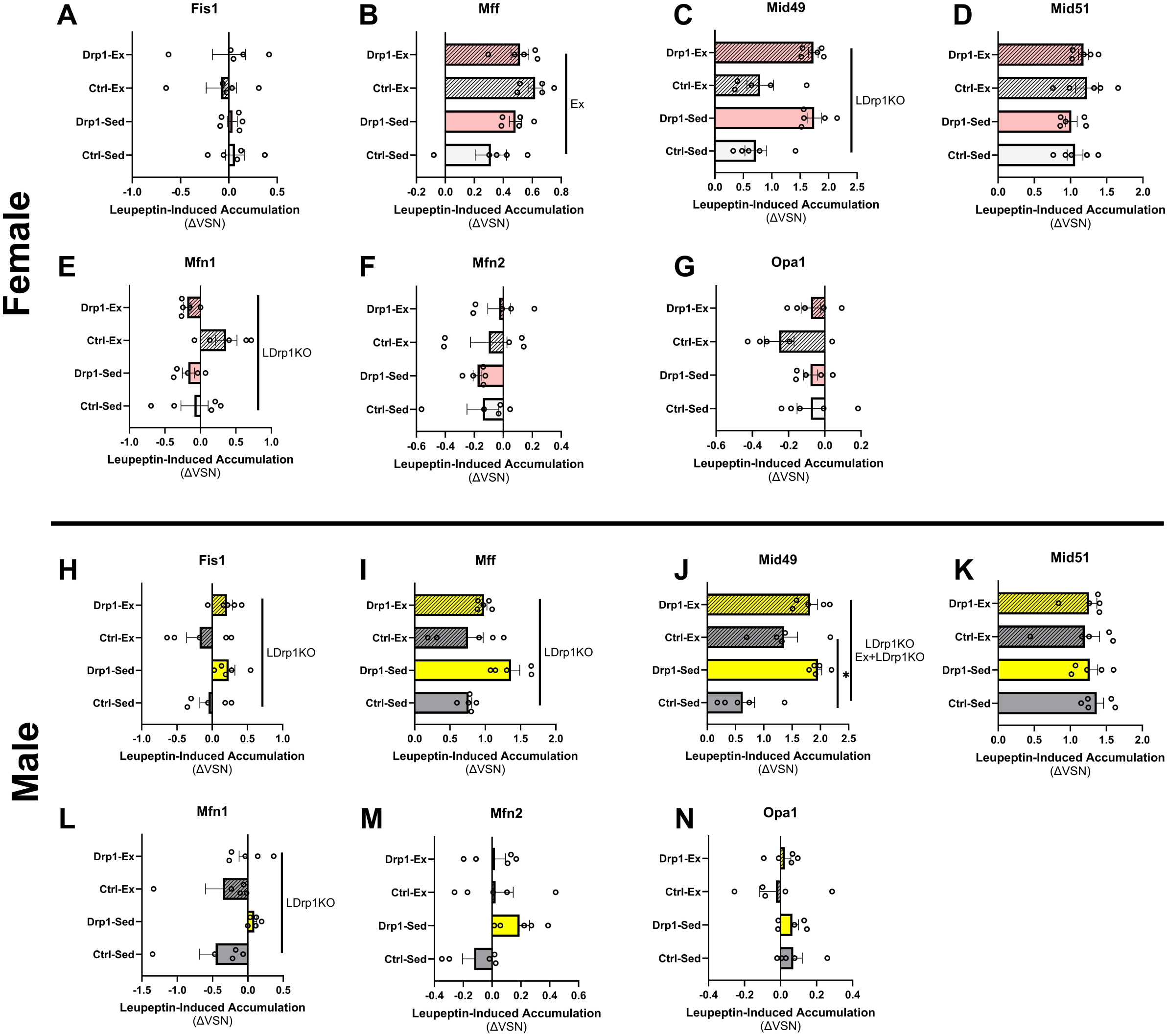
Hepatic DRP1 deletion alters leupeptin induced accumulation of mitochondrial dynamics associated proteins. Female leupeptin induced mitochondrial accumulation of **A**) FIS1, **B**) MFF, **C**) MID49, **D**) MID51, **E**) MFN1, **F**) MFN2, and **G**) OPA1. Male leupeptin induced mitochondrial accumulation of **H**) FIS1, **I**) MFF, **J**) MID49, **K**) MID51, **L**) MFN1, **M**) MFN2, and **N**) OPA1. Leupeptin-induced accumulation (ΔVSN) represents the difference between each leupeptin-treated sample and the mean of its matched saline-treated group. Data are presented as mean ± SEM (n = 5 per group). LDRP1KO and Ex indicate significant main effects of genotype and exercise, respectively; LDRP1KO × Ex indicates a significant interaction. \**P*<0.05 for indicated comparisons.

**Supplemental Figure 2:**
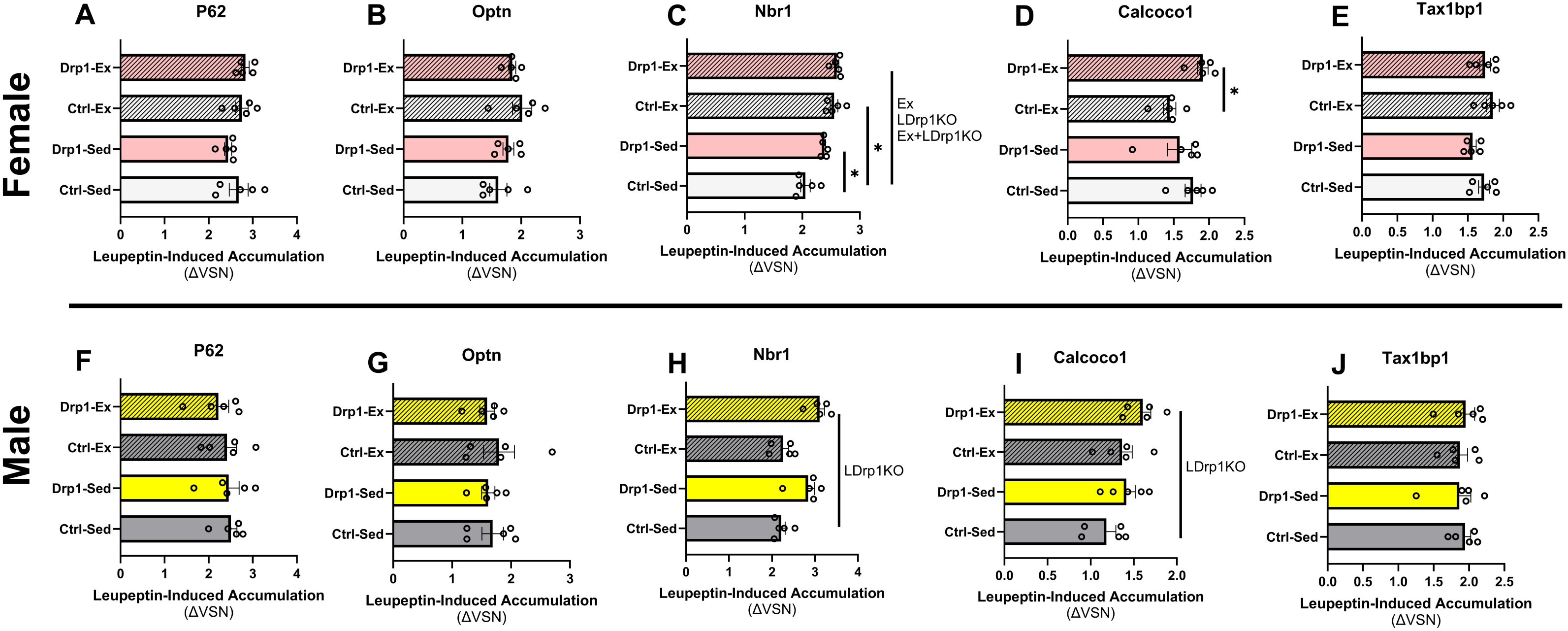
Hepatic DRP1 deletion alters leupeptin induced accumulation of ubiquitin dependent mitophagy receptors. Female leupeptin induced mitochondrial accumulation of **A**) P62, **B**) OPTN, **C**) NBR1, **D**) CALCOCO1, and **E**) TAX1BP1. Male leupeptin induced mitochondrial accumulation of **F**) P62, **G**) OPTN, **H**) NBR1, **I**) CALCOCO1, and **J**) TAX1BP1. Leupeptin-induced accumulation (ΔVSN) represents the difference between each leupeptin-treated sample and the mean of its matched saline-treated group. Data are presented as mean ± SEM (n = 5 per group). LDRP1KO and Ex indicate significant main effects of genotype and exercise, respectively; LDRP1KO × Ex indicates a significant interaction. \**P*<0.05 for indicated comparisons.

**Supplemental Figure 3:**
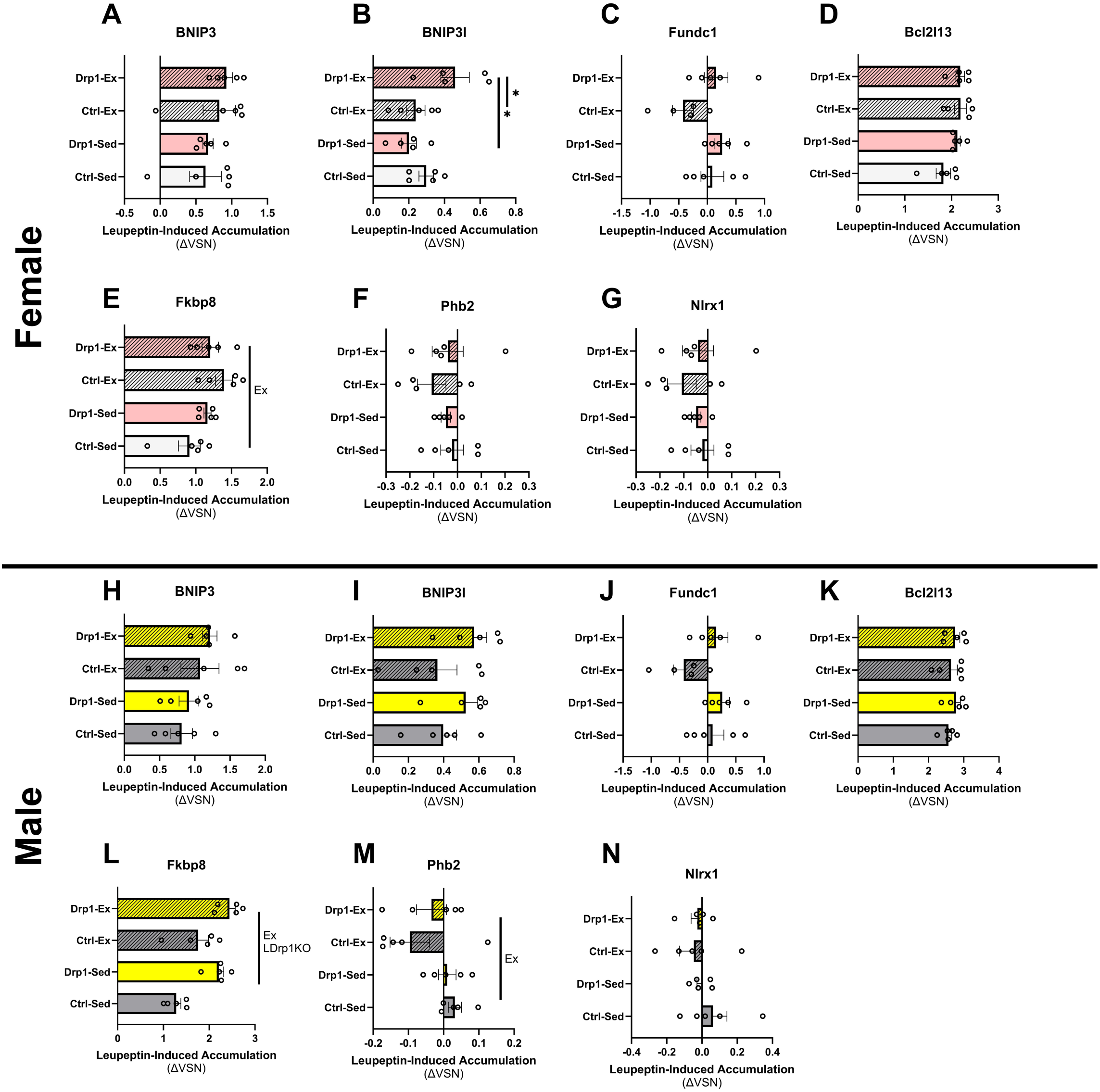
Hepatic DRP1 deletion alters leupeptin induced accumulation of ubiquitin independent mitophagy receptors. Female leupeptin induced mitochondrial accumulation of **A**) BNIP3, **B**) BNIP3L, **C**) FUNDC1, **D**) BCL2L13, **E**) FKBP8, **F**) PHB2, and **G**) NLRX1. Male leupeptin induced mitochondrial accumulation of **H**) BNIP3, **I**) BNIP3L, **J**) FUNDC1, **K**) BCL2L13, **L**) FKBP8, **M**) PHB2, and **N**) NLRX1. Leupeptin-induced accumulation (ΔVSN) was calculated relative to the corresponding saline-treated group matched by sex, genotype, and exercise condition. Data are presented as mean ± SEM (n = 5 per group). LDRP1KO and Ex indicate significant main effects of genotype and exercise, respectively. \**P*<0.05 for indicated comparisons.

**Supplemental Figure 4:**
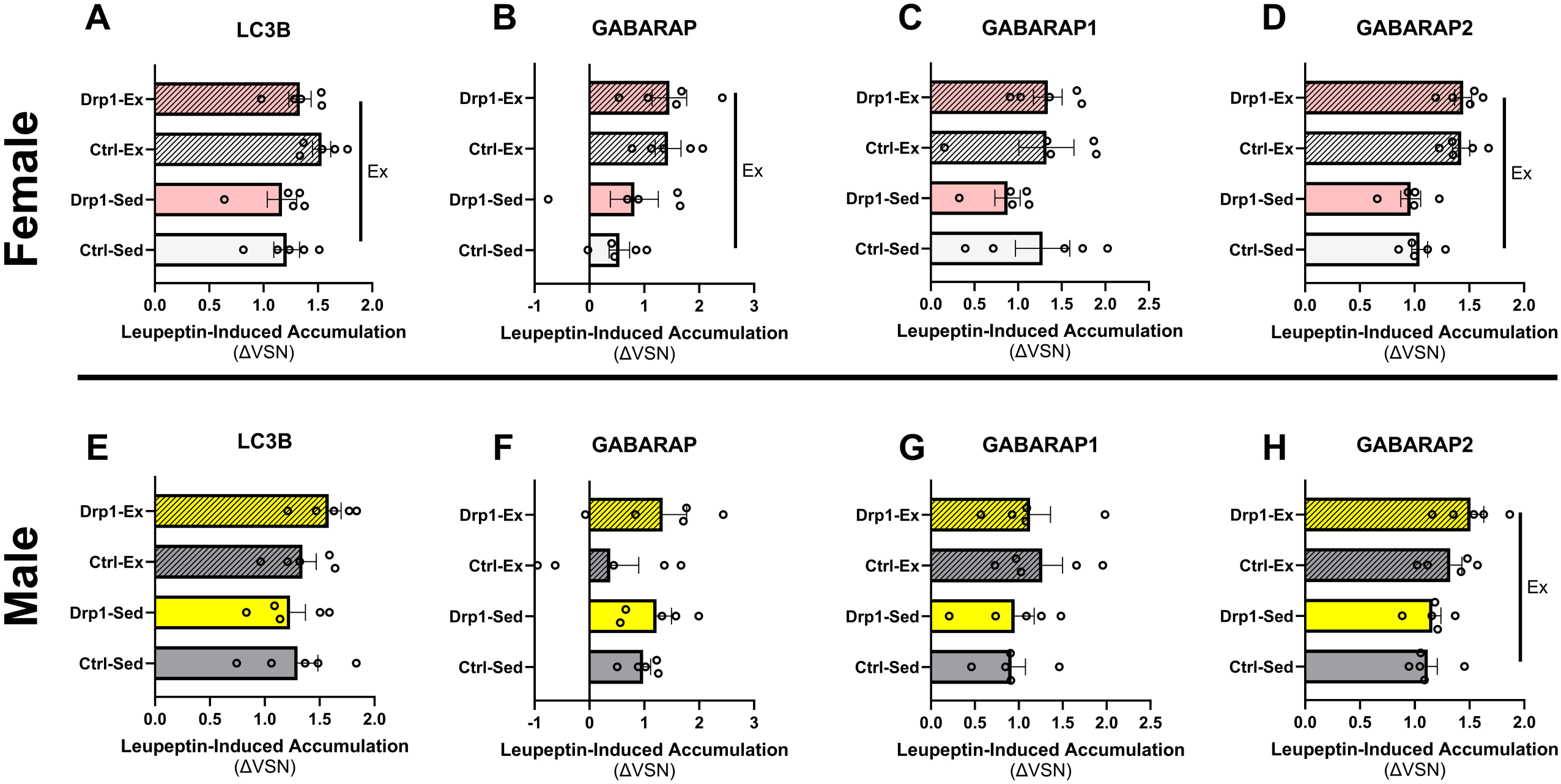
Acute exercise alters leupeptin induced accumulation of autophagosome associated proteins. Female leupeptin induced mitochondrial accumulation of **A**) LC3B, **B**) GABARAP, **C**) GABARAPL1, and **D**) GABARAPL2. Male leupeptin induced mitochondrial accumulation of **E**) LC3B, **F**) GABARAP, **G**) GABARAPL1, and **H**) GABARAPL2. Leupeptin-induced accumulation (ΔVSN) represents the difference between each leupeptin-treated sample and the mean of its matched saline-treated group. Data are presented as mean ± SEM (n = 5 per group). LDRP1KO and Ex indicate significant main effects of genotype and exercise, respectively. \**P*<0.05 for indicated comparisons.

**Supplemental Figure 5:**
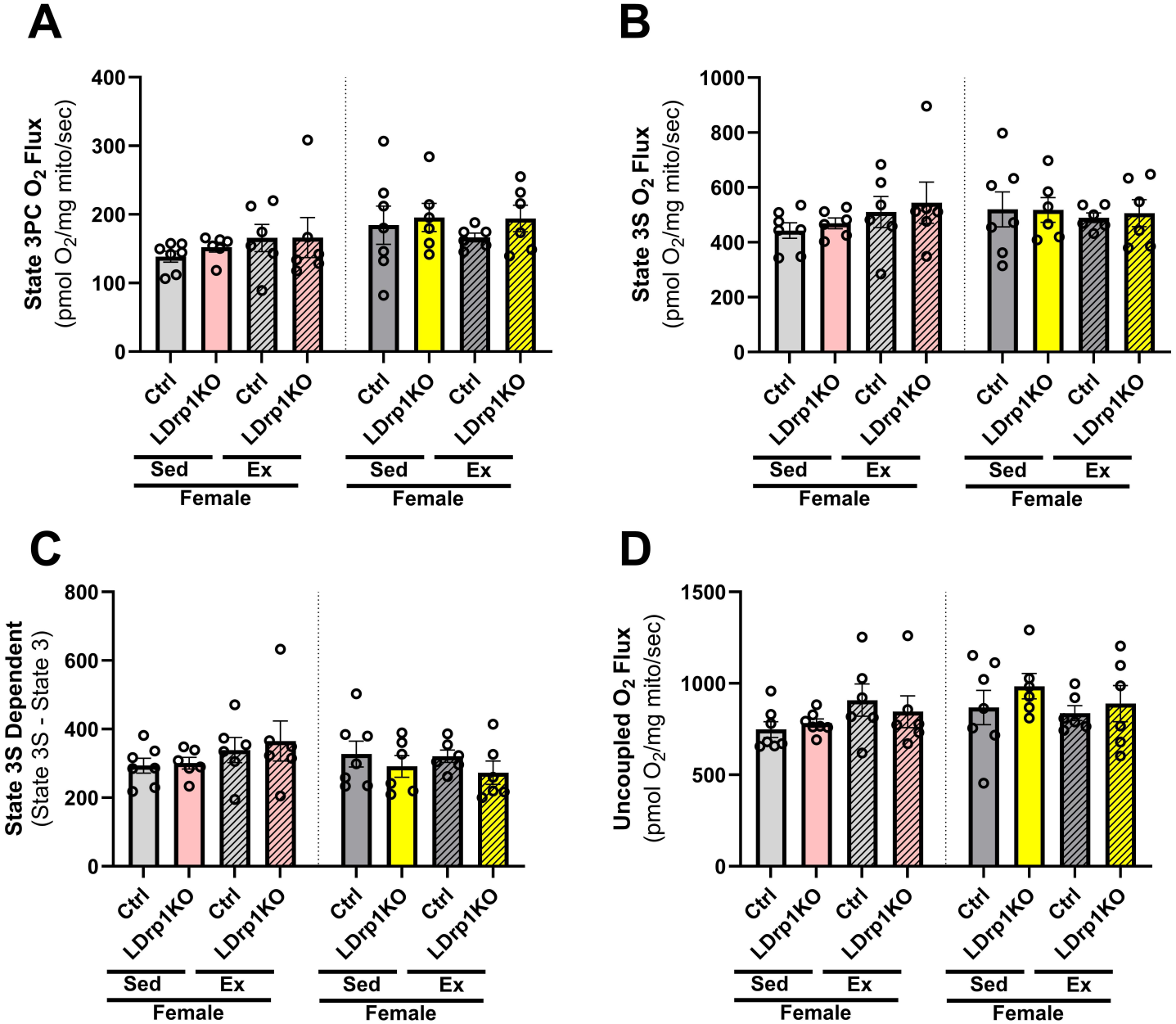
Hepatic DRP1 deletion does not alter maximal mitochondrial respiratory capacity. Palmitoyl-CoA (PCoA) supports mitochondrial **A**) Palmitoyl-carnitine (PC) supported State 3 respiration **B)** Succinate supported State 3 respiration (State 3S), **C**) Succinate-dependent respiration (State 3S – State 3), and **D**) maximal uncoupled respiration following FCCP titration. Data presented as mean ± SEM (n = 6-7 per group).

